# Eukaryote-targeted metatranscriptomics opens up uncharted archaeal diversity

**DOI:** 10.64898/2026.12.22.775932

**Authors:** Ryo Harada, Takuro Nakayama, Takashi Yoshida, Ryoma Kamikawa

## Abstract

Searching *Tara* Oceans eukaryotic metatranscriptomes for archaeal rRNAs, we uncovered overlooked, uncharacterized clades. Conserved secondary structures, essential sites, and metagenomic linkage to archaeal protein genes suggest that the largest clade represents genuine archaea with functional rRNAs, while sparse detection in metagenomes indicates low abundance. Based on its eukaryotic-fraction enrichment and high sequence diversity, we designate this clade the Eukaryotic-Fraction-Enriched Archaeal Radiation (EFEAR), highlighting microbial dark matter in the rare biosphere.

## Main text

Understanding microbial diversity is key to elucidating the evolution of life and global ecosystems. Large-scale metagenomic surveys such as *Tara* Oceans have reconstructed tens of thousands of metagenome-assembled genomes (MAGs), creating seemingly “comprehensive” catalogs of the marine microbiome (e.g., Nishimura & Yoshizawa, 2022; Sunagawa et al., 2015). However, prokaryotes— especially archaea—associated with unicellular eukaryotes remain largely unexplored. Recently, a novel archaeon with an ultra-reduced genome (238 kbp), *Candidatus* Sukunaarchaeum mirabile, was discovered from a dinoflagellate single-amplified genome (SAG) (Harada et al., 2026). Here, we hypothesize that Sukunaarchaeum was overlooked by standard amplicon and metagenomic surveys targeting the free-living prokaryotic fraction (<3 µm) because of its eukaryotic association, low abundance, and high sequence divergence.

In contrast to its rarity in DNA-based surveys, rRNA sequences of Sukunaarchaeum-related lineages (the Sukuna clade) were more frequently detected in MATOU (Marine Atlas of *Tara* Oceans Unigenes), a metatranscriptomic dataset targeting eukaryotic mRNA (Carradec et al., 2018). This is likely because archaeal rRNAs acquire adenine-rich tails (for example, via the archaeal exosome; Evguenieva-Hackenberg et al., 2014) or are captured via internal adenine-rich tracts, and rRNAs are far more abundant as transcripts than their genes as genomic DNA, potentially allowing minor lineages to be detected via RNA. Although known rRNA sequences were removed from MATOU using sequence-similarity searches (Carradec et al., 2018; Pierella Karlusich et al., 2025), highly divergent rRNAs likely escaped this filter. Collectively, these considerations raise the possibility that other eukaryote-associated, low-abundance, and divergent archaeal lineages have also been overlooked by conventional approaches and remain hidden in MATOU.

To test this, we performed a secondary-structure-based homology search (Nawrocki & Eddy, 2013) against the MATOU dataset (Pierella Karlusich et al., 2025) and recovered 1,305 putative archaeal large subunit (LSU) rRNA sequences (Fig. 1). BLAST searches against the SILVA NR99 database (Camacho et al., 2009; Quast et al., 2013) revealed that only six sequences closely matched known archaeal lineages (>95% sequence identity and >50% query coverage). These six matched three reference entries affiliated with Marine Group II, Aenigmaarchaeota, and Asgardarchaeota, forming three distinct placements in the tree (Fig. 1, open symbols a–c). Thus, consistent with MATOU’s rRNA-removal pipeline (Carradec et al., 2018; Pierella Karlusich et al., 2025), the vast majority of the recovered putative LSU rRNA sequences did not share high sequence identity with known archaeal lineages.

**Figure 1.**
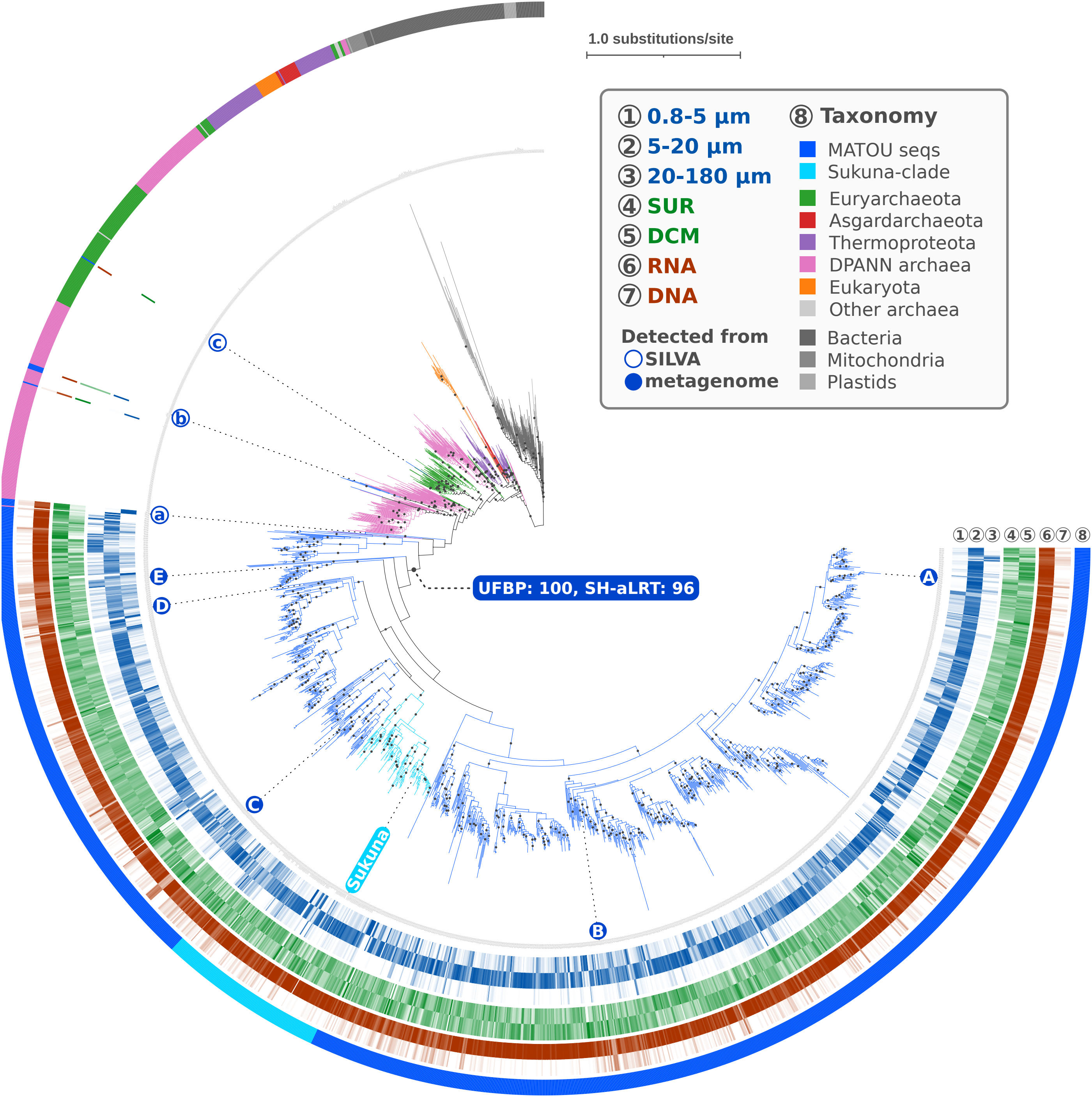
Maximum-likelihood (ML) tree based on LSU rRNA sequences. The ML tree was inferred from an alignment comprising 1,896 LSU rRNA sequences with 2,101 nucleotide sites. Dots at nodes represent high statistical support (SH-aLRT ≥ 95% and UFBP ≥ 95%). Outer rings (1–8) display the relative abundance across size fractions (1: 0.8–5 µm; 2: 5–20 µm; 3: 20–180 µm), water depths (4: surface [SUR]; 5: deep chlorophyll maximum [DCM]), and data types (6: metatranscriptome [RNA]; 7: metagenome [DNA]), as well as taxonomic affiliations (8). Open and filled circles indicate MATOU sequences were detected in the SILVA NR99 database (a–c) and *Tara* Oceans metagenome assemblies (A–E), respectively. The scale bar represents 1.0 substitutions per site.

In the maximum-likelihood phylogeny, the MATOU sequences were distributed across archaeal diversity, excluding close relationships with bacteria, eukaryotes, and organelles (blue branches in Fig. 1). Apart from the six SILVA-matching sequences, most MATOU sequences branched near or within parts of the DPANN superphylum, yet none were placed within established archaeal lineages with high statistical support (Fig. 1). This weakly supported placement, likely affected by long-branch attraction (LBA), reflects the limited resolution of rRNA-based phylogenies for deep archaeal relationships. Indeed, the DPANN superphylum and Thermoproteota were not recovered as monophyletic in our rRNA-based tree, despite their well-established monophyly in multi-gene phylogenomic analyses (e.g., Baker et al., 2025; Harada et al., 2026). Despite this uncertainty in deep placement, 95% of the MATOU sequences (1,240/1,305) formed a large, strongly supported monophyletic clade (UFBP = 100%, SH-aLRT = 96%) including Sukunaarchaeum (Fig. 1). Given its dominance and robust support, we focused subsequent validation and ecological analyses on this major clade.

If the MATOU major clade truly represents a novel archaeal lineage, small subunit (SSU) rRNA sequences would also be expected to be recovered alongside LSU rRNA. We performed a similar search and phylogenetic analysis for SSU rRNA in the MATOU dataset, recovering 391 putative archaeal SSU rRNA sequences. Notably, none of the MATOU SSU rRNA sequences closely matched those of known lineages in the SILVA NR99 database using the same thresholds. In the resulting SSU rRNA phylogeny, 96% of the MATOU SSU rRNA sequences (377/391) formed a large, strongly supported clade including Sukunaarchaeum (Fig. S1; UFBP = 99%, SH-aLRT = 100%). Because both the LSU and SSU major clades include Sukunaarchaeum, they likely represent the same lineage. If these rRNA genes are derived from hidden but genuine archaeal diversity, a small number of metagenomic contigs might carry both rRNA genes. We therefore searched the *Tara* Oceans metagenomic assemblies (Assemblies_1000nt; Delmont et al., 2022) for sequences matching the LSU and SSU major clades. Although the number of hits was small, we identified metagenomic contigs showing high similarity (>95% sequence identity and >50% query coverage) to MATOU LSU/SSU rRNA sequences (five placements, A–E in Fig. 1; four placements, A–D in Fig. S1). Most of these contigs were short fragments encoding a single rRNA gene. However, the MATOU LSU/SSU rRNA sequences at position B in both trees matched the same metagenomic contig (TARA_ARC_GGZZ_SSUU_QQSS_KKQQ_000005065394; 20,147 bp; 34.7% GC). In addition to the rRNA genes, this contig encoded nine functionally annotated proteins, including ribosomal proteins (uS7 and uS12), archaeal peptide chain release factor 1 (aRF1), and archaeal/eukaryotic elongation factor 2 (EF2), along with five hypothetical ORFs and three tRNA genes (Fig. 2a). Together with the Sukunaarchaeum genome, this metagenomic contig provides direct genomic evidence linking the independently reconstructed LSU and SSU major clades as the same archaeal lineage.

**Figure 2.**
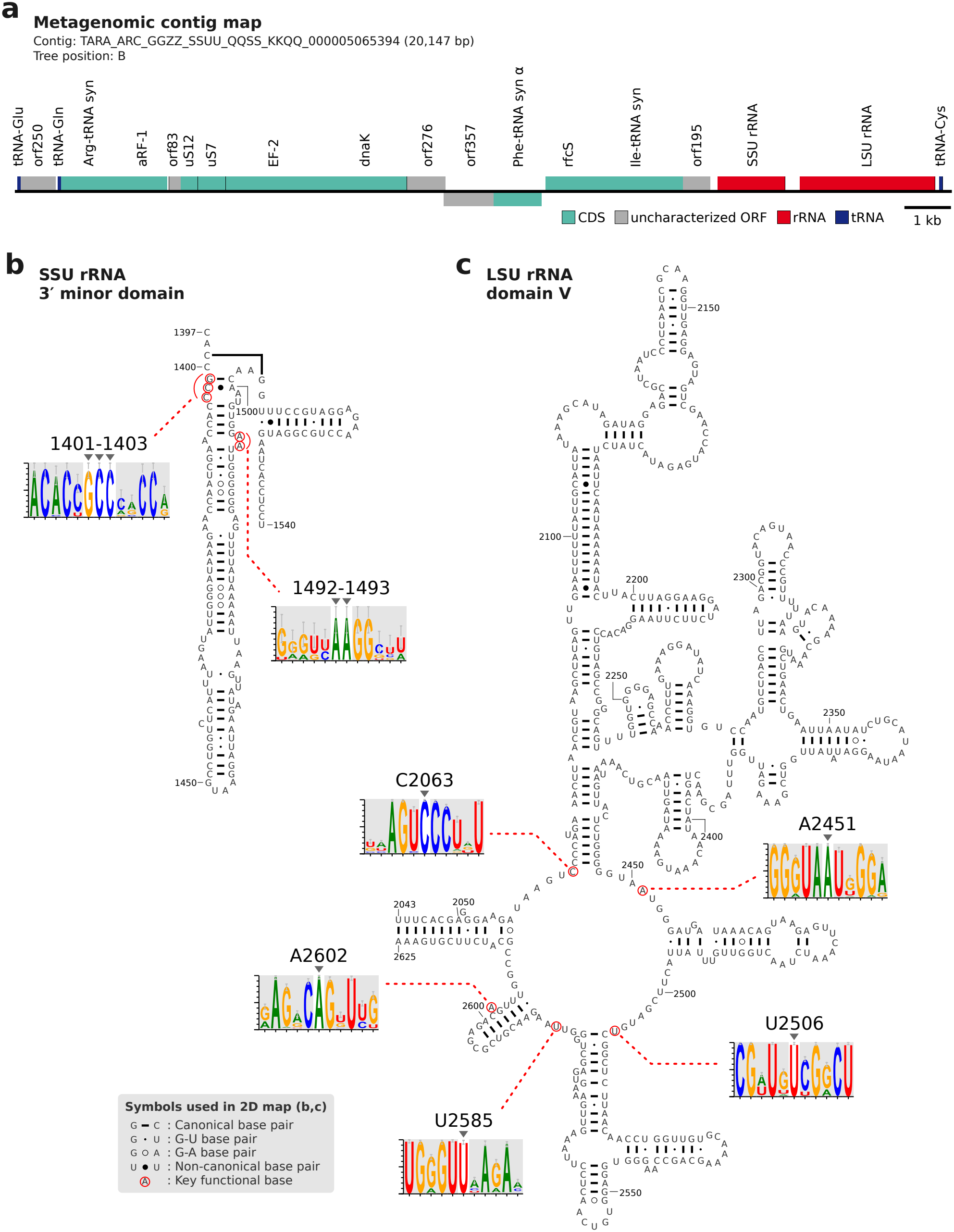
Genomic map and rRNA features of a representative contig. (a) Genomic map of the 20,147 bp metagenomic contig (TARA_ARC_GGZZ_SSUU_QQSS_KKQQ_000005065394, corresponding to tree position B in Figs. 1 & S1). Predicted coding sequences (CDSs), uncharacterized open reading frames (ORFs), rRNA genes (SSU and LSU), and tRNA genes are color-coded as indicated in the key. (b, c) Predicted secondary structures of the SSU rRNA 3′ minor domain (b) and the LSU rRNA domain V (c) encoded on the metagenomic contig. Base-pairing interactions and key functional residues—including decoding center nucleotides in the SSU rRNA (positions 1401–1403 and 1492–1493) and peptidyl transferase center (PTC) residues in the LSU rRNA (C2063, A2451, U2506, U2585, and A2602)—are indicated according to the symbol key. Nucleotide positions follow *Escherichia coli* numbering. Sequence logos embedded alongside the structures depict nucleotide conservation across the major clade for each key functional site and five nucleotides upstream and downstream.

To characterize the rRNA sequences of the major clade, we evaluated secondary structures of representative metagenomic sequences and the conservation of key functional sites across the entire clade. Specifically, we examined domain V of LSU rRNA, which forms the peptidyl transferase center (PTC) responsible for peptide bond formation, and the 3′ minor domain of SSU rRNA, which is essential for mRNA decoding. In both domains, complementary stem structures required to maintain proper secondary folding were conserved (Fig. 2b, c). Similar stem conservation was also observed in other metagenomic major-clade sequences covering these domains (two LSU and two SSU sequences in Fig. S2). We further examined the conservation of universally essential nucleotides directly involved in translation across the entire major clade. We focused on five critical residues in the LSU PTC (C2063, A2451, U2506, U2585, and A2602; *Escherichia coli* numbering) and five residues across two regions in the SSU decoding center (G1401, C1402, C1403, A1492, and A1493; *E. coli* numbering) (Nissen et al., 2000; Ogle et al., 2001; Rodnina, 2018). All these functionally essential nucleotides were highly conserved across the diverse sequences of the major clade (logos in Fig. 2b, c). Taken together, the preservation of both secondary structures and key functional nucleotides strongly suggests that the rRNAs of the major clade are functional and capable of proper folding and participation in translation.

To investigate the ecological characteristics of this major clade, we examined the occurrence data (RPKM) provided with the MATOU dataset. At least one sequence of the major clade was detected at all 88 analyzed stations, indicating a global marine distribution. We further evaluated its distribution across size fractions, depths, and DNA versus RNA relative abundance. While no clear distribution bias was observed between surface (SUR) and deep chlorophyll maximum (DCM) depths (Figs. 1 & S1, green heatmaps), most sequences (80% for LSU, 990/1,240; 79% for SSU, 299/377) were more abundant in the 5–20 µm size fraction than in other fractions (Figs. 1 & S1, blue heatmaps). Because free-living archaeal cells are typically less than 1 µm in size and would largely pass through the 5 µm filter, this enrichment suggests a particle-associated lifestyle, although it remains unclear whether the associated particles are biotic or abiotic. At least some may be eukaryotic cell-associated given the discovery of Sukunaarchaeum from a dinoflagellate SAG and its highly reduced genome. Furthermore, comparing metagenomic and metatranscriptomic coverage in the corresponding fractions revealed that the vast majority of sequences (99% for LSU, 1,222/1,240; 96% for SSU, 362/377) showed higher relative abundance in RNA than in DNA, with 42% of LSU sequences (516/1,240) and 46% of SSU sequences (174/377) completely undetected (RPKM = 0) in the metagenomic samples (Figs. 1 & S1, orange heatmaps). Even after poly-A selection and *in silico* rRNA removal, the relative abundance of most of these sequences remained higher in RNA than in DNA. Combined with the lack of metagenomic detection for over 40% of them, this suggests that many members of the clade are low-abundance archaea that are difficult to recover from DNA-based surveys.

One of the notable evolutionary features of the major clade is its high sequence divergence. The SSU rRNA sequence on the metagenomic contig shared only 63.9% identity with that of Sukunaarchaeum (Fig. S3a). Even accounting for the accelerated evolutionary rates commonly observed in symbiotic or host-associated microbes, this identity is well below the phylum-level threshold (75%) proposed by Yarza et al. (2014), indicating a deep evolutionary divergence between the two lineages. Comparable divergence was also observed in pairwise comparisons of LSU rRNA and the uS12 protein (Fig. S3b, c). These findings indicate that the uncovered major clade is not a narrow group, but rather a broad evolutionary radiation encompassing diverse lineages.

Based on its size-fraction enrichment and sequence diversity, we designate this previously overlooked archaeal major clade the Eukaryotic-Fraction-Enriched Archaeal Radiation (EFEAR). Future efforts to obtain high-quality genomes and identify the cellular entities of EFEAR members will further clarify their biology and evolutionary history. Notably, a small number of MATOU LSU/SSU rRNA sequences unaffiliated with known archaeal lineages were also detected outside EFEAR (Figs. 1 & S1), suggesting that EFEAR may represent only part of the hidden archaeal diversity. While our analyses support the monophyly of EFEAR, our findings would not be diminished even if this clade turns out to be an LBA artifact; rather, such a case would imply an even broader diversity of independent, uncharacterized lineages spanning the archaeal tree. Overall, our study demonstrates that RNA-based approaches combined with secondary-structure homology searches can address blind spots in conventional DNA-based surveys, representing a first step toward understanding a vast, previously undetected fraction of microbial dark matter in the rare biosphere.

## Methods

### Search and extraction of archaeal rRNA sequences from MATOU

Among the five metagenomic and metatranscriptomic assembly datasets surveyed by Harada et al. (2026), the Marine Atlas of *Tara* Oceans Unigenes v1 (MATOU-v1; Carradec et al., 2018) was the only dataset in which Sukuna-clade sequences were detected, and MATOU was therefore selected as the target for archaeal rRNA searches in this study. Because an updated version (MATOU-v1.5; Pierella Karlusich et al., 2025) incorporating additional data is available, we searched the MATOU-v1.5 assembly for archaeal large subunit (LSU) and small subunit (SSU) rRNA sequences using Infernal (v1.1.5; Nawrocki & Eddy, 2013) with rRNA covariance models from the Rfam database (v15.1; LSU: families RF02541, RF02540, and RF02543; SSU: families RF00177, RF01959, and RF01960; Ontiveros-Palacios et al., 2025). LSU and SSU rRNA regions were identified using cmsearch with the --cut_ga option. When hits from multiple cellular domains (Bacteria, Archaea, and Eukaryota) were detected on the same contig, the contig was assigned to the domain with the highest total bit score. Sequences assigned to Archaea were extracted and filtered based on sequence length and total bit score (LSU: length greater than 800 nt and bit score greater than 200, corresponding to an E-value of approximately 1e-56; SSU: length greater than 300 nt and bit score greater than 100, corresponding to an E-value of approximately 6e-25). In addition, we extracted the MATOU-v1.5 sequences corresponding to the Sukuna-clade sequences previously identified in MATOU-v1 (Harada et al., 2026).

### Phylogenetic analysis

The same workflow was applied independently to the LSU and SSU rRNA phylogenetic analyses. To obtain reference sequences, one representative genome was selected from each archaeal family and each bacterial phylum based on the Genome Taxonomy Database (GTDB, release 232; Parks et al., 2022), and their LSU and SSU rRNA sequences were extracted using Barrnap (v1.10.5; Seemann, 2013/2026). In addition, nuclear, mitochondrial, and plastid rRNA sequences of 18 representative eukaryotic species were obtained from GenBank (Benson et al., 2013). These reference sequences were combined with the corresponding MATOU rRNA sequences for a preliminary phylogenetic analysis.

Sequences were aligned using MAFFT (v7.525; --localpair --maxiterate 1000 --adjustdirectionaccurately; Katoh & Standley, 2013), trimmed using trimAl (v1.5; -gt 0.5; Capella-Gutiérrez et al., 2009), and used to infer an initial maximum-likelihood tree with IQ-TREE (v3.1.3; Wong et al., 2026) under the GTR+FO+G4 model. Based on this initial tree, non-archaeal MATOU sequences (including bacterial and mitochondrial sequences) were removed. The remaining sequences were then realigned and retrimmed using the same parameters, yielding final alignments of 1,896 sequences and 2,101 sites for LSU rRNA, and 1,209 sequences and 1,443 sites for SSU rRNA. Final phylogenetic trees were inferred with IQ-TREE using an extensive tree search (--ninit 2000 --ntop 200 --nbest 20 --nstop 2000 --nmax 20000) under the same model. Branch support was evaluated using 1,000 ultrafast bootstrap replicates (Hoang et al., 2018) and 1,000 SH-aLRT replicates (Guindon et al., 2010).

### Quality control and novelty assessment of MATOU rRNA sequences

To verify that the retained putative archaeal MATOU sequences represent genuine, previously uncharacterized rRNAs, we performed multiple validation steps. First, chimera checking was conducted using VSEARCH (v2.32.0; --uchime_ref; Rognes et al., 2016) against the SILVA NR99 database (release 138.2; Quast et al., 2013), confirming that no chimeric sequences were present. Second, the sequences were searched against the entire Rfam database using cmscan in Infernal to confirm that they did not correspond to non-rRNA genes. Third, to confirm that the MATOU rRNA sequences were not protein-coding sequences, candidate open reading frames (ORFs) were predicted and translated using TransDecoder (v5.7.1; TransDecoder, 2015/2026) and searched against the NCBI clustered_nr database using BLASTp (Camacho et al., 2009), which yielded no hits to functional proteins. Finally, to assess sequence novelty, we performed BLASTn searches against the SILVA NR99 database; sequences showing >95% sequence identity and >50% query coverage were classified as known lineages and indicated with open symbols on the phylogenetic tree (Fig. 1).

### Identification and annotation of *Tara* Oceans metagenomic contigs

To identify the genomic contigs corresponding to the MATOU rRNA sequences, we performed BLASTn searches (>95% sequence identity and >50% query coverage) against the unbinned *Tara* Oceans metagenomic assembly dataset (Assemblies_1000nt; Delmont et al., 2022) using rRNA sequences of the major clade as queries. Among the retrieved contigs, only a single contig (TARA_ARC_GGZZ_SSUU_QQSS_KKQQ_000005065394) yielded hits to both LSU and SSU rRNA sequences. For this contig, initial genome annotation was performed using the DFAST web server (Tanizawa et al., 2018), and functional annotation of predicted ORFs was conducted using BLASTp and PSI-BLAST against the NCBI clustered_nr database. Remaining unannotated ORFs were subjected to tertiary structure prediction using the AlphaFold 3 web server (Abramson et al., 2024), followed by structural homology searches using the Foldseek web server (van Kempen et al., 2024).

### rRNA secondary structure modeling and conservation of functional sites

Secondary structures of the LSU and SSU rRNAs were modeled by mapping the rRNA sequences onto established secondary structure templates of *Escherichia coli* and the archaeon *Haloarcula marismortui* from the Comparative RNA Web-2 database (Cannone et al., 2002), guided by Infernal predictions. To evaluate the conservation of functionally essential sites across the major clade sequences, key residues in LSU domain V and the SSU 3′ minor domain, together with five flanking positions on each side, were extracted from the alignments and visualized as sequence logos.

### Occurrence and abundance analysis based on environmental metadata

To evaluate the ecological characteristics of the major clade, we performed sample-level abundance analyses based on reads per kilobase per million mapped reads (RPKM) across *Tara* Oceans samples, using the metatranscriptomic and metagenomic occurrence datasets accompanying MATOU-v1.5. First, we assessed the presence or absence of the major clade sequences at each sampling station across all available samples regardless of size fraction, depth, or sequencing type (metatranscriptomic or metagenomic). Next, because the sequenced depths and size fractions varied among stations, we restricted subsequent abundance comparisons to samples from three size fractions (0.8–5 µm, 5–20 µm, and 20–180 µm) and two depth layers (surface, SUR; and deep chlorophyll maximum, DCM) to eliminate sampling bias and ensure fair comparisons; mesopelagic (MES) samples were excluded because they were not sequenced across all three size fractions. Within this dataset, we selected matched subsets for each comparison: metatranscriptomic RPKM values from 168 samples for size-fraction comparisons, metatranscriptomic RPKM values from 184 samples for depth comparisons, and metatranscriptomic and metagenomic RPKM values from 215 samples for DNA/RNA comparisons. When multiple replicates were available for the same condition, their RPKM values were averaged prior to analysis. For each sequence, RPKM values were summed for each condition, normalized to a total of 1.0, and visualized as a heatmap.

### Pairwise sequence identity analysis

SSU and LSU rRNA nucleotide sequences and uS12 amino acid sequences were extracted from 12 representative archaeal genomes, Sukunaarchaeum, and the metagenomic contig (TARA_ARC_GGZZ_SSUU_QQSS_KKQQ_000005065394). Sequences were aligned separately for each gene using MAFFT (--localpair --maxiterate 1000), and sites containing gaps in any sequence were removed using trimAl (-gt 1.0) to retain only ungapped positions shared across all 14 sequences. Pairwise sequence identities were then calculated from the ungapped sites of the trimmed alignments (retaining 1,151, 2,365, and 116 sites for SSU rRNA, LSU rRNA, and uS12, respectively) and visualized as a heatmap.

## Data Availability

Data available from Zenodo (DOI: 10.5281/zenodo.25516018).

## Acknowledgment

This work was supported in part by JSPS KAKENHI, 22H00385 (T.Y.), 23K27226 (T.N.), 24K21929 (R.K.), 25K02334 (R.K.), and 26KJ0177 (R.H.); the Institute for Fermentation, Osaka (IFO), G-2024-1-011 (R.K.) and G-2025-2-067 (T.N.). Computations in this study were partially performed on the Super Computer System, Institute for Chemical Research, Kyoto University.

