## Supplementary Figure 1 for "Eukaryote-targeted metatranscriptomics opens up uncharted archaeal diversity"

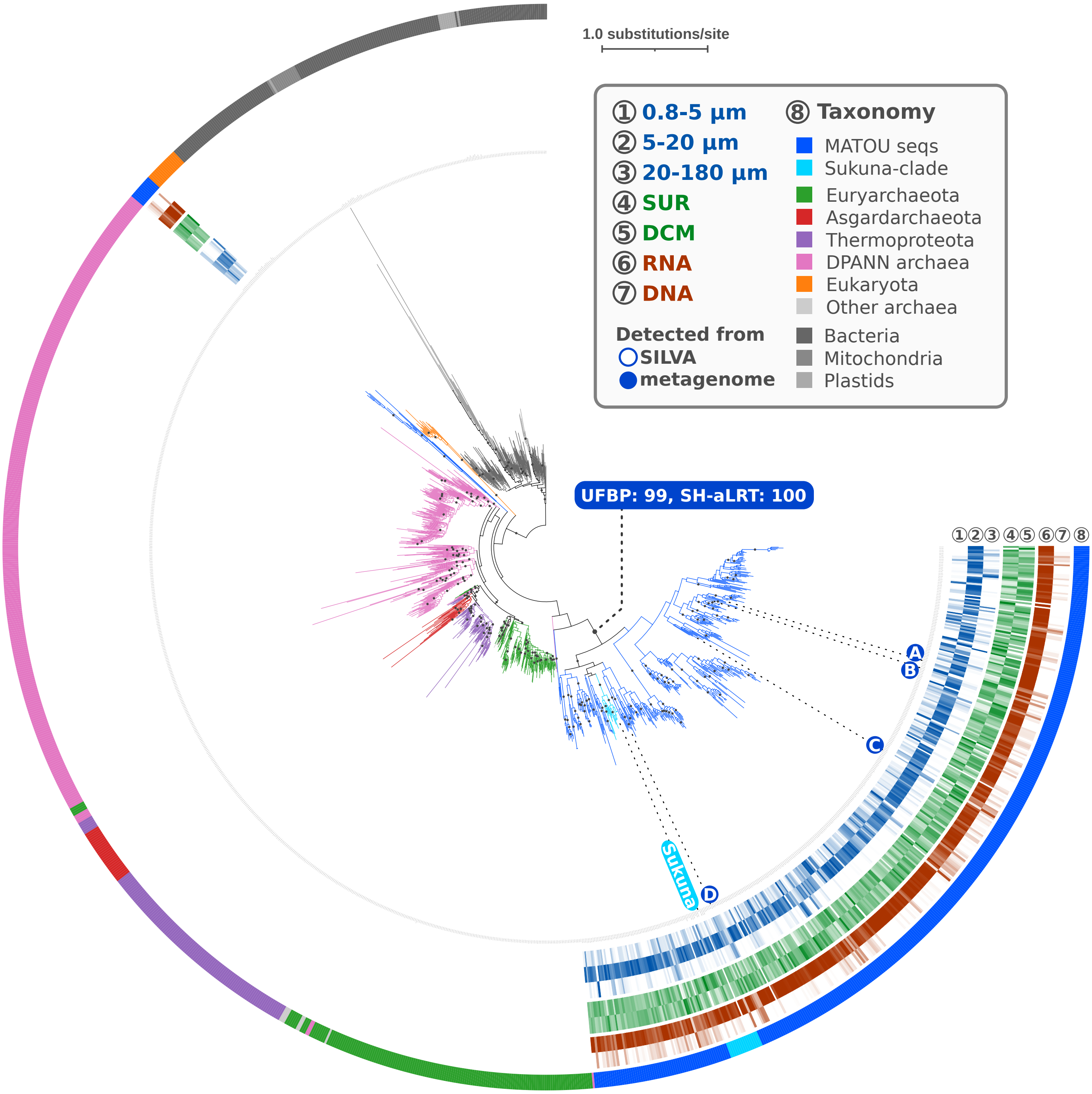


**Figure S1. Maximum-likelihood (ML) tree based on SSU rRNA sequences.** The ML tree was inferred from an alignment comprising 1,209 SSU rRNA sequences with 1,443 nucleotide sites. Dots at nodes represent high statistical support (SH-aLRT ≥ 95% and UFBP ≥ 95%). Outer rings (1–8) display the relative abundance across size fractions (1: 0.8–5 µm; 2: 5–20 µm; 3: 20–180 µm), water depths (4: surface [SUR]; 5: deep chlorophyll maximum [DCM]), and data types (6: metatranscriptome [RNA]; 7: metagenome [DNA]), as well as taxonomic affiliations (8). Filled circles indicate whether the sequences were detected in *Tara* Oceans metagenome assemblies (A–D). The scale bar represents 1.0 substitutions per site.
