## Supplementary Figure 2 for "Eukaryote-targeted metatranscriptomics opens up uncharted archaeal diversity"

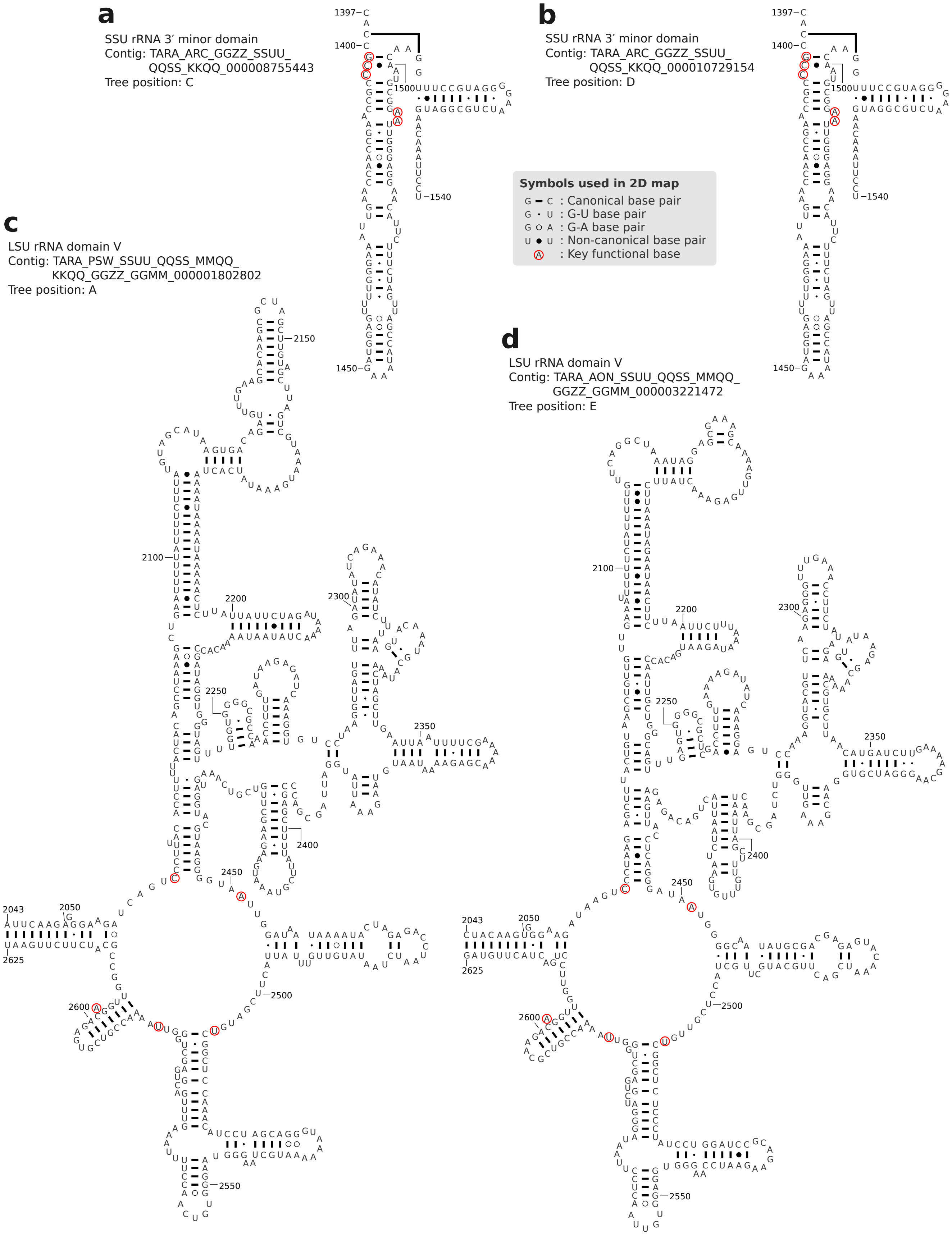



**Figure S2. Predicted secondary structures of the rRNA domains.** (a, b) Predicted secondary structures of the 3′ minor domain in SSU rRNA. (c, d) Predicted secondary structures of domain V in LSU rRNA. The corresponding positions in the phylogenetic trees (Figs. 1 & S1) are indicated as "Tree position: X". Nucleotide positions follow *Escherichia coli* numbering.
