## Supplementary Figure 3 for "Eukaryote-targeted metatranscriptomics opens up uncharted archaeal diversity"

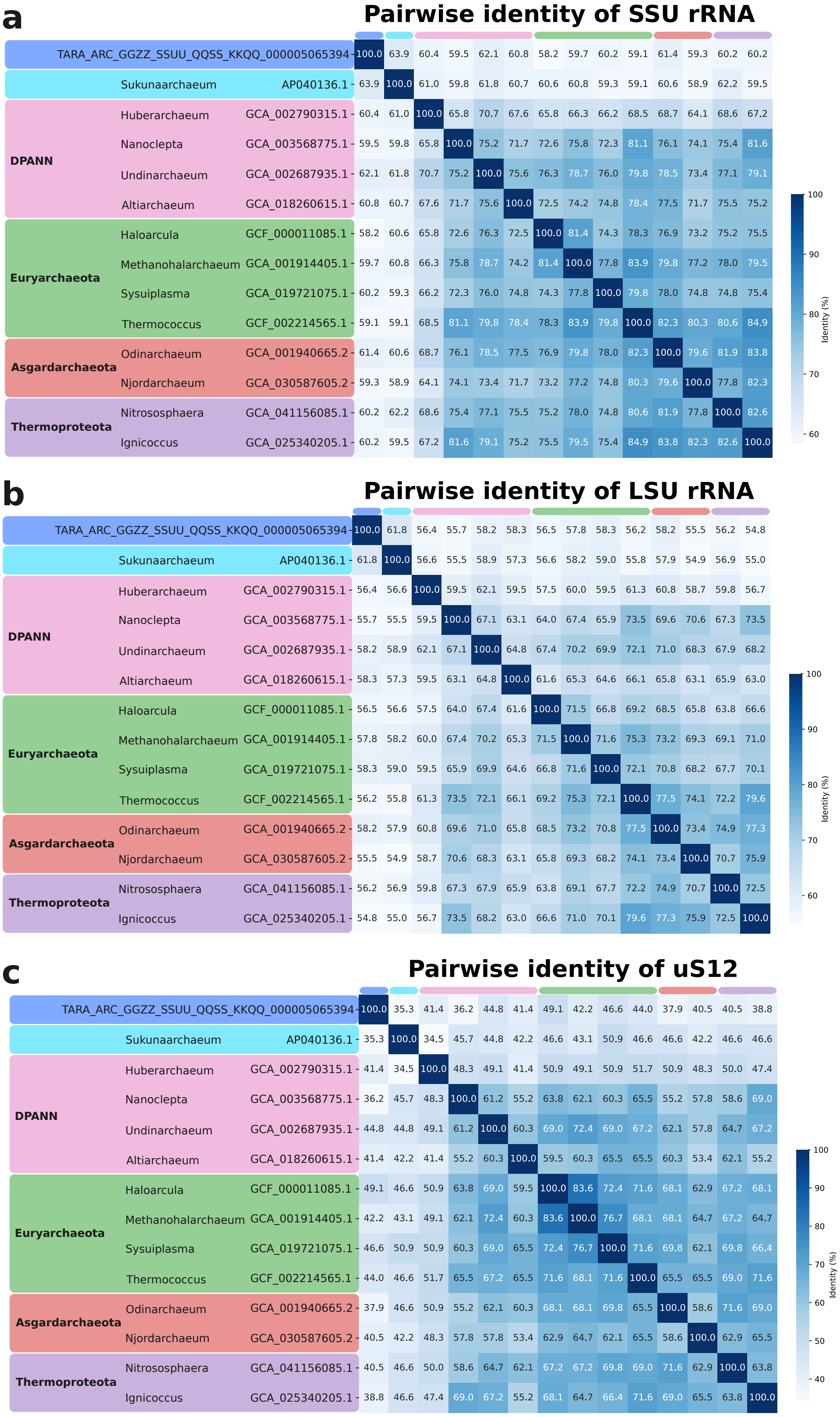


**Figure S3. Pairwise sequence identity of SSU rRNA, LSU rRNA, and uS12.** (Heatmaps show pairwise sequence identities (%) for SSU rRNA nucleotide sequences (a), LSU rRNA nucleotide sequences (b), and uS12 amino acid sequences (c) among the metagenomic contig (TARA_ARC_GGZZ_SSUU_QQSS_KKQQ_000005065394), *Candidatus* Sukunaarchaeum mirabile, and 12 representative archaeal genomes spanning four major lineages (DPANN, Euryarchaeota, Asgardarchaeota, and Thermoproteota). Values in each cell indicate percent sequence identity calculated from ungapped alignment positions shared across all 14 sequences (1,151 nucleotide sites for SSU rRNA, 2,365 nucleotide sites for LSU rRNA, and 116 amino acid sites for uS12).
